# The Fastest ‘Quick and Easy’ RNA Quality Assessment: Use of Sodium-Borate or of Household Borax as Running Buffer for RNA Gel Electrophoresis

**DOI:** 10.64898/2026.12.04.771405

**Authors:** Danielle M. Isfeld, Mary Ellen R Boudreau, Aditya K. Virpariya, Evan Dreilich, Vaishnavi L. Gopaul, Mousumi Majumder, Neal Melvin, J. Michael Charette

**Affiliations:** Department of Chemistry, Brandon University, Brandon, Manitoba, Canada; Department of Biology, Brandon University, Brandon, Manitoba, Canada; Children’s Hospital Research Institute of Manitoba, Winnipeg, Manitoba, Canada; Paul Albrechtsen Research Institute, CancerCare Manitoba, Winnipeg, Manitoba, Canada Corresponding Author: J. Michael Charette

**Keywords:** ribosomal RNA, RNA integrity, agarose gel electrophoresis, sodium-borate, borax

## Abstract

The quality (integrity, presence of high molecular weight species, and absence of degradation products) of RNA samples is essential to successful downstream applications. RNA quality assessment is best done by gel electrophoresis, with high-quality RNA yielding sharp bands corresponding to the 18S and 25/28S rRNAs. Traditional electrophoresis buffers used for RNA quality assessment, such as Tris-acetate-EDTA (TAE), are prone to electrolyte exhaustion, overheating, and smeary band resolution or require the addition of toxic denaturants. Here, we find that boric acid - a component of Tris-Borate-EDTA (TBE) - when used by itself as a sodium-borate (or borax) buffer tolerates significantly higher voltages (up to 120V) and thus cuts the run times of the agarose electrophoresis assay nearly in half while yielding excellent separation of RNA. This is seen by the resolution of yeast and human 18S and 25/28S rRNAs. We thus propose that boric acid gels can be used as a ‘quick and easy’ assessment of RNA sample integrity prior to downstream applications.

## Introduction

Prior to using RNA in experimental and analytical manipulations, researchers typically assess RNA quantity (by OD_260_ or other methods) and purity (by OD_260/280_ for protein and OD_260/230_ for phenol, guanidine, and other extraction contaminants). Additionally, RNA integrity – demonstrated by the presence of high-molecular-weight species, sharp 25/28S and 18S ribosomal RNAs (rRNAs) in a 2:1 ratio, and the absence of degradation products – should also be assessed due to RNA’s inherent susceptibility to RNase degradation and alkaline hydrolysis (Schroeder et al., 2006). For this, researchers turn to gel electrophoresis to determine RNA sample integrity. However, most methods are cumbersome and time-consuming. Here, we propose an experimental protocol that we have optimized and termed the ‘quick and easy’ RNA quality assessment gel electrophoresis.

A ‘quick and easy’ RNA quality assessment relies on two premises. One, the electrophoresis is designed to be performed ‘quickly’ by running the gel at high voltages and thus should use a buffer system capable of dissipating the heat produced while maintaining a high tolerance to electrolyte exhaustion. Previously, for DNA electrophoresis, sodium-borate gel running buffer was shown to exhibit prolonged tolerance to electrolyte exhaustion and a higher capacity to dissipate heat relative to traditional gel running buffers such as Tris-acetate-EDTA (TAE) or Tris-borate-EDTA (TBE) (Brody & Kern, 2004). This results in sodium-borate buffer tolerating a higher voltage and thus a significantly shorter running time (Brody et al., 2004).

RNA gel electrophoresis presents additional challenges as RNA often contains complex secondary structures that are difficult to resolve without the addition of denaturants. Thus, in the second ‘quick and easy’ premise, the proposed sodium-borate buffer is easy in that it does not use a complicated buffer system and toxic denaturants which contribute to the complexity and time-commitment associated with traditional RNA gel electrophoresis. To accurately resolve RNA species based on size for analytical purposes, RNA samples are typically heat denatured (often accompanied by the addition of denaturing agents such as urea, formamide, and/or formaldehyde) and run in denaturing agarose gels (most commonly including formaldehyde) (Brody et al., 2004; Charette & Baserga, 2010). These denaturants increase the time and complexity of RNA electrophoresis and produce toxic waste products that require special handling and disposal.

Based on the success of the sodium-borate buffer for rapid DNA electrophoresis (Brody & Kern, 2004), we asked if it can also be used to quickly resolve RNA - and specifically to be used as a quick way to easily assess RNA quality and integrity. An assessment of the success of this ‘quick and easy’ sodium-borate buffer would be its ability to distinctly resolve the prominent bands corresponding to the yeast 25S rRNA (28S in humans) of the large ribosomal subunit and the 18S rRNA of the small ribosomal subunit.

Here, we show that sodium-borate buffer resolves RNA, as previously reported for DNA, at higher running voltages and thus significantly shorter electrophoresis times. Based on our results, we propose that sodium-borate buffer is ideal for the ‘quick and easy’ assessment of RNA integrity by significantly simplifying the electrophoresis, decreasing the gel running time, and eliminating most of the health and environmentally hazardous chemicals along with their costly disposal. Furthermore, we find that sodium-borate buffer can be replaced with a dilute household borax solution, further increasing cost efficiency.

## Materials and Methods

### Equipment

1. 1.5 mL microcentrifuge tubes, sterile
2. 15 mL conical bottom centrifuge tubes, sterile
3. P1000, P200, P20 micropipettes and sterile micropipette tips
4. Nanospectrophotomer
5. Agarose gel mini-gel (such as BioRad Mini-Sub Cell GT Cell and BioRad PowerPack Basic)
6. Agarose gel imaging equipment (such as BioRad ChemiDoc MP Imaging System)

### Reagents and Chemicals

1. Electrophoresis grade agarose
2. 1x TAE buffer, 1x sodium-borate buffer **or** 1x household borax buffer
3. 10 mg/mL ethidium bromide

### Sample Preparation and Handling

1. Sterile, distilled, deionized (MilliQ) water (ddH_2_O; for RNA resuspension and dilution of stock to working concentrations)
2. Ice (for keeping RNA cold during sample preparation and loading)
3. -20°C freezer (yeast RNA sample storage)
4. -80°C freezer (human RNA sample storage)

### Buffers

#### 10 mg/mL of Ethidium Bromide

Prepare **100 mL** of **10 mg/mL** ethidium bromide according to Sambrook et al. (Sambrook J et al., 1982).

**Caution: Ethidium bromide intercalates nucleic acid molecules for visualization and thus is listed as a potential mutagen. Stock, dilute solutions, and gels should be handled with care, appropriate PPE should be worn, and materials should be disposed of according to the standards in your region. Ethidium bromide solution is light sensitive; wrap tubes in foil to protect from light.**

#### Tris-Acetate-EDTA (TAE) Buffer

Prepare **1 L of 10x TAE** buffer according to Sambrook et al. (Sambrook J et al., 1982).

#### Sodium-Borate Buffer

To make **1 L** of **20x Sodium-Borate** buffer according to Brodie and Kern (Brody & Kern, 2004):

a. Dissolve all reagents in 700 mL of ddH_2_O, mix thoroughly and continuously with stirring:

- 45 g boric acid (0.7 M; MW 61.83)
- 8 g NaOH (0.2 M; MW 40.00)
b. No pH adjustment required
c. Top up to 1 L with ddH_2_O
d. Do not autoclave
e. Store sodium-borate buffer at room temperature
f. Caution: see hazard note below for Boric acid

#### Household Borax Buffer

To make **1 L of 10x Household Borax** buffer according to Molloy et al. (Molloy et al., 2022):

a. Dissolve all reagents in 800 mL of ddH_2_O, mix thoroughly with stirring:

- 10 g Household borax (sodium tetraborate decahydrate; 26.2 mM; MW 381.36)
b. No pH adjustment required
c. Top up to 1 L with ddH_2_O
d. Do not autoclave
e. Store household borax solution at room temperature

**Caution: Boric acid (including household borax) is classified as a non-flammable irritant to the skin and lungs and may cause reproductive toxicity with high-frequency exposure.**

**Solutions should be handled with care, appropriate PPE should be worn, and materials should be disposed of according to the standards in your region.**

#### 5x agarose gel loading buffer

Prepare and store **5x agarose gel loading buffer** as needed compatible with TAE buffered gel electrophoresis according to Sambrook et al. (Sambrook J et al., 1982).

To make **10 mL** of **5x Sodium-Borate gel loading buffer**:

Gel loading dye compatible for use with sodium-borate and household borax buffer systems.

a. Mix all reagents in a 15 mL conical bottom centrifuge tube by inversion or brief vortexing:

− 2.50 mL 20x sodium-borate buffer
− 2.50 mL 100% glycerol (25% by volume; MW 92.09)
− 0.50 g Ficoll 400 (5% by volume; MW 400,000)
− 2.00 mL 0.175% orange G (0.035% by volume; MW 452.38)
− 700 µL 0.5% bromophenol blue (0.035% by volume; MW 669.96)
− 700 µL 0.5% methyl orange (0.035% by volume; MW 327.34)
− 100 µL 4% xylene cyanol (0.040% by volume; MW 538.61)
− Top to 10 mL with ddH_2_O
b. 5x Sodium-Borate gel loading dye can be stored at room temperature

## Methods

### Yeast RNA Sample Preparation

1. Total yeast RNA samples were prepared via the one step hot formamide extraction of RNA from *Saccharomyces cerevisiae* method described by Daniel Shedlovskiy et al (Shedlovskiy et al., 2017).

**Note 1:** All yeast total RNA was extracted from a GAL1::3xHA-Emg1 strain (YPH499 background; Bernstein et al., 2004), carrying a p414GPD-3xFLAG-GW-Emg1-D90G plasmid. However, we propose that this methodology would be successful for all *Saccharomyces cerevisiae* strains.

**Note 2:** The quality and quantity (A_260/280_) of the total yeast RNA sample was quantified using the Implen NanoPhotometer NP80.

### Human RNA Sample Preparation

1. Total human RNA samples were extracted using the miRNeasy Mini Kit (Cat #217004, Qiagen, ON, Canada) from breast cancer cell lines, *Homo sapiens* (hs) 578-T (Hs 578T) (Cat. Number HTB-126) and SK-BR-3 or SKBR3 (Cat. Number HTB-30), both purchased from American Type Cell Culture, ATCC and maintained following manufacturer protocol (Gopaul et al.2024; Nault & Majumder, 2025). The quality of the RNA was measured with a Tecan NanoQuant Plate with a 260/280 ratio around 2, and concetration of 2µg/µL was considered for further assays.

**Note:** We propose that the methodology described here would be successful for a multitude of RNA sample types/sources and total RNA extraction methods outside the context of yeast (*Saccharomyces cerevisiae*) and human (*Homo sapiens*).

### Traditional RNA Agarose Gel Electrophoresis in TAE

1. Traditional 1x TAE agarose gel electrophoresis was performed according to Green and Sambrook. with ethidium bromide added to the gel (Green & Sambrook, 2019).
2. Once the gel is cooled to a hand-held temperature (approximately 55-60°C), add 5 µL of 10 mg/mL ethidium bromide stock solution. Gently swirl the agarose/ethidium bromide solution to mix without incorporating air bubbles into the solution and pour into a gel casting tray. 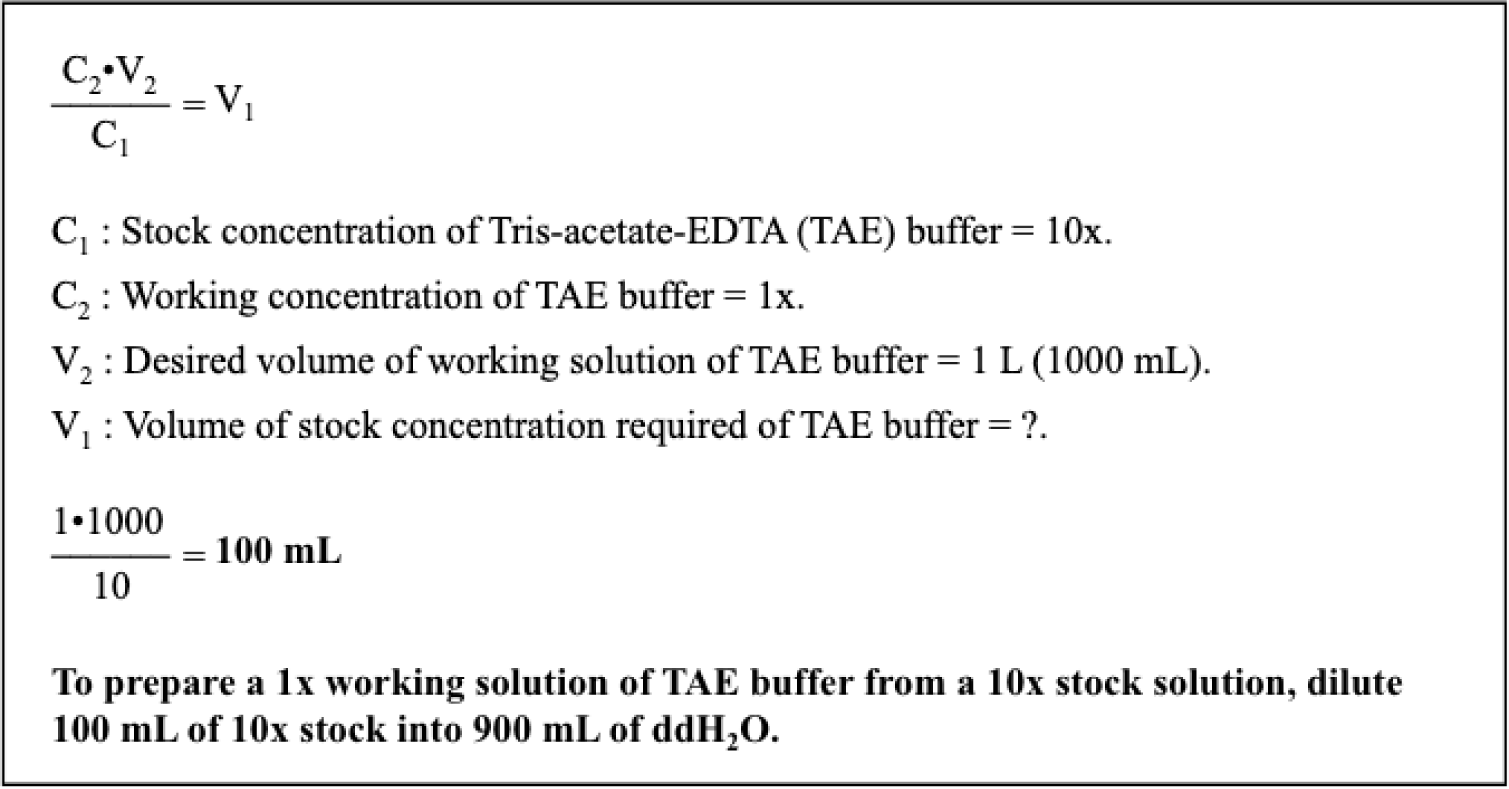
3. Run the gel electrophoresis at a constant running voltage of 60 V. 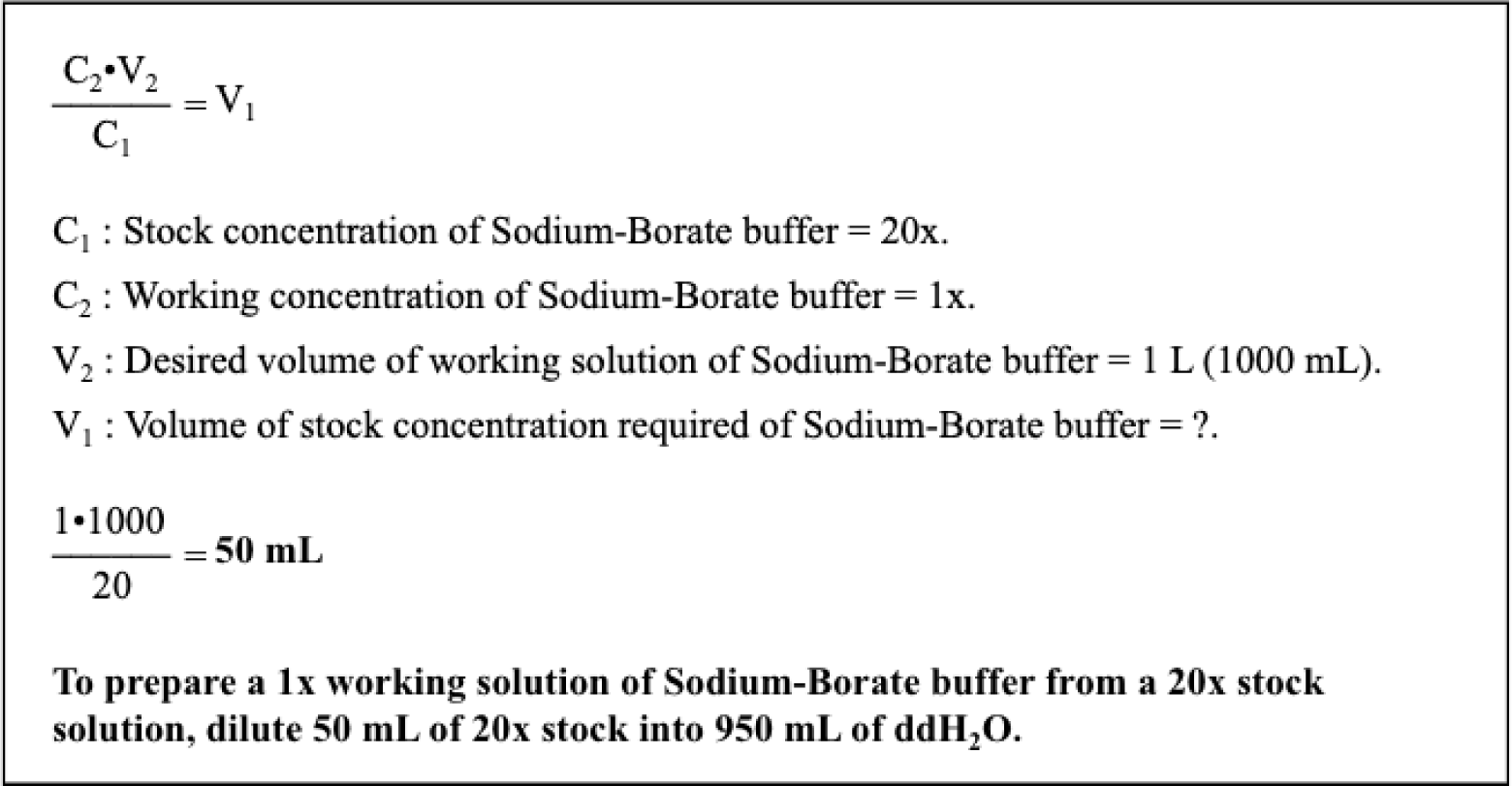

**Note:** TAE buffer may tolerate slightly higher running voltages (80 V). However, to maintain the structural integrity of the 1.25% agarose gel, best results are achieved at a lower running voltage.

1. The resulting agarose gel was imaged using the Bio-Rad ChemiDoc MP Imaging System and the ethidium bromide photographic imaging filter with optimal auto-exposure settings.

### ‘Quick and Easy’ RNA Quality Assessment using Sodium-Borate Running Buffer or Household Borax

1. Prepare a 1.25% (by volume; 50 mL final mini-gel volume) agarose/1x sodium-borate **or** 1x household borax buffer gel.

`o` Gently heat the agarose/1x buffer solution to completely solvate the agarose powder.
`o` While the agarose/1x buffer solution cools, dam the agarose casting tray with masking tape and insert comb.
`o` Allow the agarose/1x buffer solution to cool to 55-60°C (until the solution flask can be hand-held) before casting the agarose gel to minimize leakage, uneven polymerization, and cracking of the casting tray.
`o` If adding ethidium bromide to the gel, add 5 µL of ethidium bromide to the cooled (55- 60°C) agarose/1x buffer solution and mix gently by swirling the solution without incorporating air bubbles. Immediately pour the solution into an agarose casting tray.

**Note**: Staining following electrophoresis by soaking the gel in an ethidium bromide bath is not recommended for RNA gel electrophoresis.

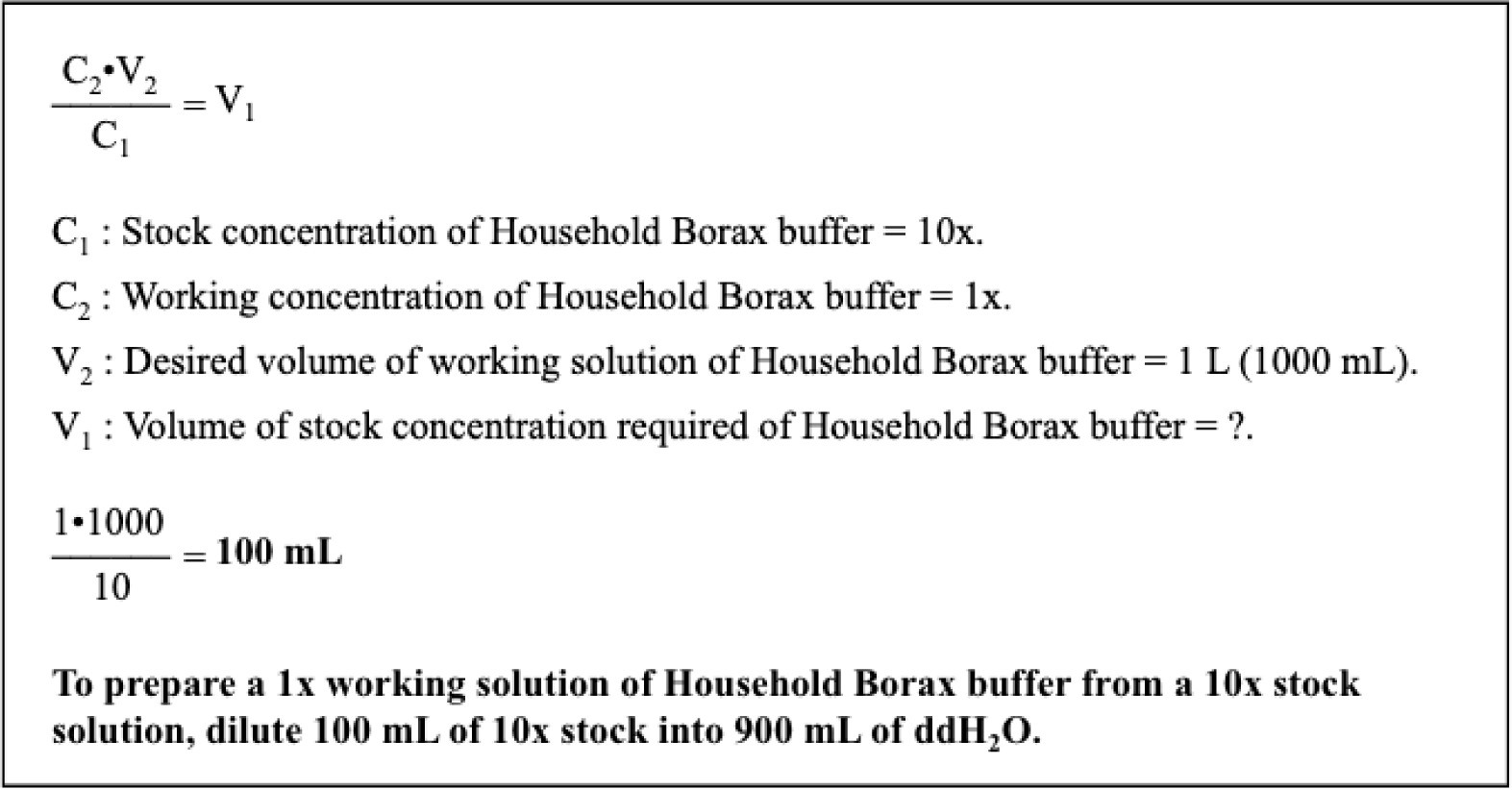

1. Once solidified, remove the well comb and gel cast scaffolding and fill the agarose gel electrophoresis running chamber with just enough 1x sodium-borate running buffer to cover the gel.
2. Prepare and load samples.

- For every 5 µL of total RNA sample, add 1 µL of 5x sodium-borate agarose gel loading dye to the sample prior to loading.

**Note 1:** For comparison of the different buffer systems, all gels (TAE, sodium-borate, household borax) were loaded with 8 µL of 0.5 µg/µL 1 Kb+ DNA ladder (Invitrogen Life Technologies; 10787018) (lane one; left-hand lane) and 2.5 µg of yeast total RNA sample (lane two; right-hand lane) with 0.5 µL of 5x sodium-borate RNA loading dye.

**Note 2:** To demonstrate the compatibility of sodium-borate running buffer with human total RNA, one gel (Figure 2) includes a third lane containing 2.5 µg of human total RNA with 1 µL of 5x sodium-borate loading dye.

1. Begin gel electrophoresis at 90 V until all loading dyes have left the wells and entered the gel. The running voltage can then be maintained at 120 V until completion of the electrophoresis.
2. The gel was imaged using the Bio-Rad ChemiDoc MP Imaging System with the corresponding ethidium bromide filter and optimal auto-exposure settings.

## Results and Discussion

The use of sodium-borate buffer – capable of tolerating high running voltages – in RNA gel electrophoresis significantly reduces the time needed for RNA quality and integrity analysis. The same is true for the use of dilute household borax buffer. Furthermore, lacking the requirement of the addition of hazardous chemical denaturants, and thus intricate set-up protocols, this non-denaturing RNA gel electrophoresis for RNA integrity determination has optimized both the ‘quick’ and ‘easy’ premises of the proposed RNA quality assessment. Lastly, we confirm that the sodium-borate buffer is compatible with samples of yeast and human total RNA to increase the versatility of the proposed system.

To first answer the question of compatibility of sodium-borate buffer with RNA electrophoresis, we present a direct comparison between TAE - traditionally used to resolve RNA for quality and integrity assessment (Freed & Baserga, 2010) of the 18S and 25/28S ribosomal subunits - and sodium-borate buffer. The comparison of the TAE versus sodium-borate gels in Figure 1 (i and ii) demonstrates the ability of sodium-borate buffer to effectively resolve the yeast 18S and 25S rRNA components of the small and large subunits of the ribosome and establishes the usefulness of this buffer system for RNA quality assessment. However, the most striking difference between the two buffer systems is their ability to tolerate electrolyte exhaustion and thus an elevated (or diminished) running voltage. The TAE gel could only tolerate a running voltage of 60-80V (ran at 60V in Figure 1-i) in order to maintain gel integrity whereas the sodium-borate gel (Figure 1-ii) tolerated a running voltage of 80-120V (up to 20V/cm) without loss of structural integrity. This cut the electrophoresis time nearly in half. We also note that TAE gels run at higher voltages (100V; similar to sodium-borate gels) completely melted (Figure S1), with the buffer reaching 70°C relative to 28°C (6°C above room temperature) for the sodium-borate gel. Overall, we report that sodium-borate buffer increases the system’s tolerance to electrolyte exhaustion which allows for high gel-running voltages that cut the gel running times nearly in half, thereby reducing cost and time investment, while maintaining excellent band resolution.

**Figure 1.**
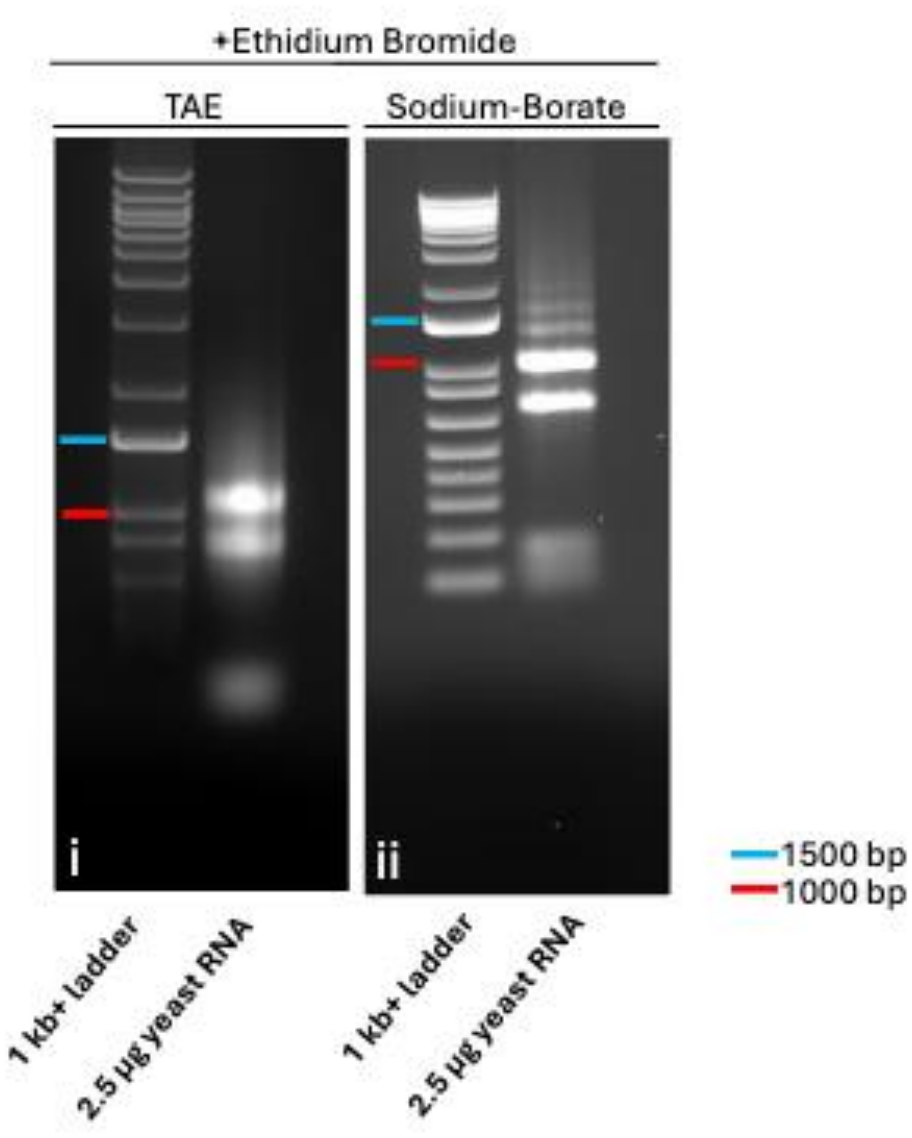
Sodium-borate gels resolve yeast RNA as well as traditional TAE RNA gels. TAE (i) and sodium-borate (ii) agarose gels, both containing ethidium bromide, were loaded identically with 8 µL of 1 Kb+ DNA ladder (on each left; Invitrogen) and 2.5 µg of yeast total RNA (second lane of each panel), each in their respective TAE or sodium-borate loading dye. Both buffer systems clearly resolve the yeast 25S (runs as ∼1200 bp, actual size 3,396 ntds) and 18S (runs as ∼800 bp, actual size 1800 ntds) rRNAs. The TAE gel (i) was run at 60 V (10V/cm) for 1 hour and 25 minutes. The key methodology improvement is the sodium-borate gel (ii) being able to tolerate 120 V (20V/cm), which cuts the run time nearly in half at 45 minutes.

To further explore the versatility of sodium-borate electrophoresis buffer, we asked if it also resolves human RNA. For this, we included human total RNA (from the Hs 578-T cell line) alongside total yeast RNA. The resulting sodium-borate gel (Figure 2) shows no loss of integrity (poor quality RNA shown in Figure S2) after being subjected to elevated running voltages (120V). Importantly, the total human RNA (lane three) is well resolved and displays a distinct banding pattern at ∼2000 and ∼850 bp corresponding with the human 28S and 18S rRNAs. Together, these results indicate that sodium-borate running buffer is compatible with human RNA and can be used to assess sample quality and integrity.

**Figure 2.**
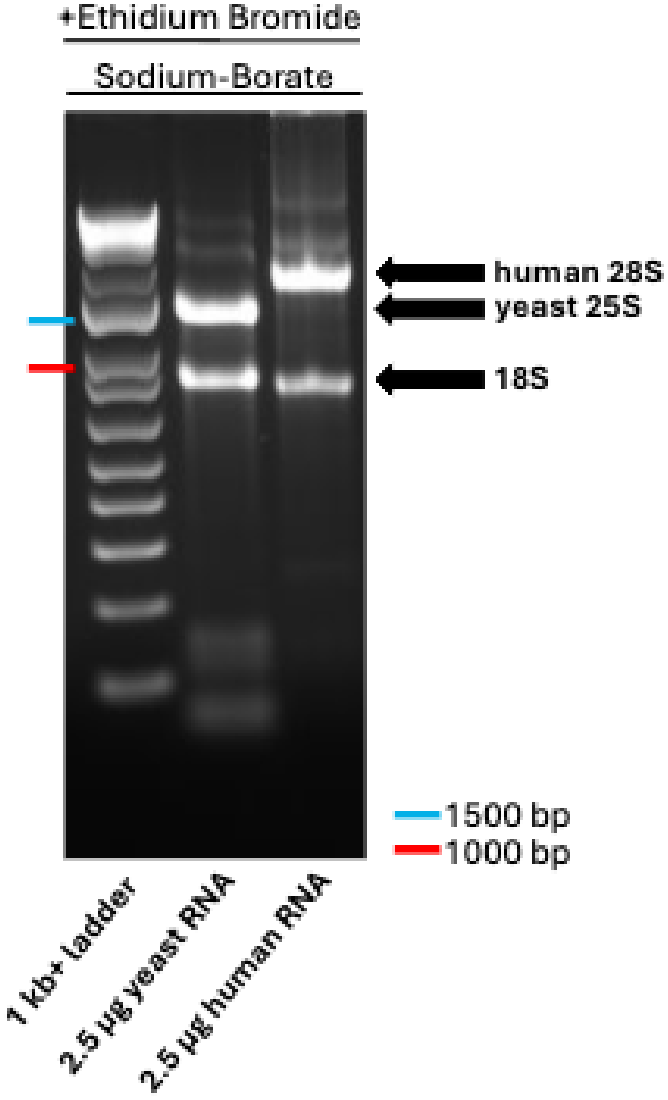
Sodium-Borate agarose gel electrophoresis can resolve total human RNA. In a sodium-borate gel containing ethidium bromide, lane one (left-most) contains 8 µL of 1 Kb+ DNA ladder while lanes two and three are loaded with 2.5 µg of yeast and human total RNA, respectively, with 0.5 µL of sodium-borate 5x gel loading dye. Efficient separation of the total human RNA is seen by the presence of distinct bands migrating as ∼2000 bp and ∼850 bp for the human 28S (5070 ntds) and 18S rRNAs (1869 ntds), in line with the efficient resolution of the yeast 25S and 18S rRNAs. Of note, the human LSU 28S rRNA is slightly larger than its yeast 25S rRNA counterpart.

Lastly, we assessed if commercially available sodium-borate, also known as household borax (sodium tetraborate; Na_2_B_4_O_7_ • 10 H_2_0), dissolved in water can resolve RNA and could serve as an accessible and cost-effective alternative to sodium-borate running buffer. A direct performance (heat tolerance and band resolution) comparison between sodium-borate buffer and dilute household borax running buffers shows (Figure 3) that dilute household borax is as effective at tolerating high running voltage while maintaining agarose gel integrity and RNA sample resolution. As a part of preparing this manuscript, Abdulhadi Albaser has also recently published the use of borax for RNA gel electrophoresis. However, the published method lacked clear instructions, the use of a sodium-borate specific agarose gel loading dye and ultimately concluded that replication of the experiment to validate findings (as shown here) would be required (Albaser, 2026). While we maintain that sodium-borate eliminates the high costs associated with RNA gel electrophoresis by the removal of expensive and toxic denaturants, further reductions in cost by using dilute household borax makes the method accessible to undergraduate teaching labs and low-budget research labs.

**Figure 3.**
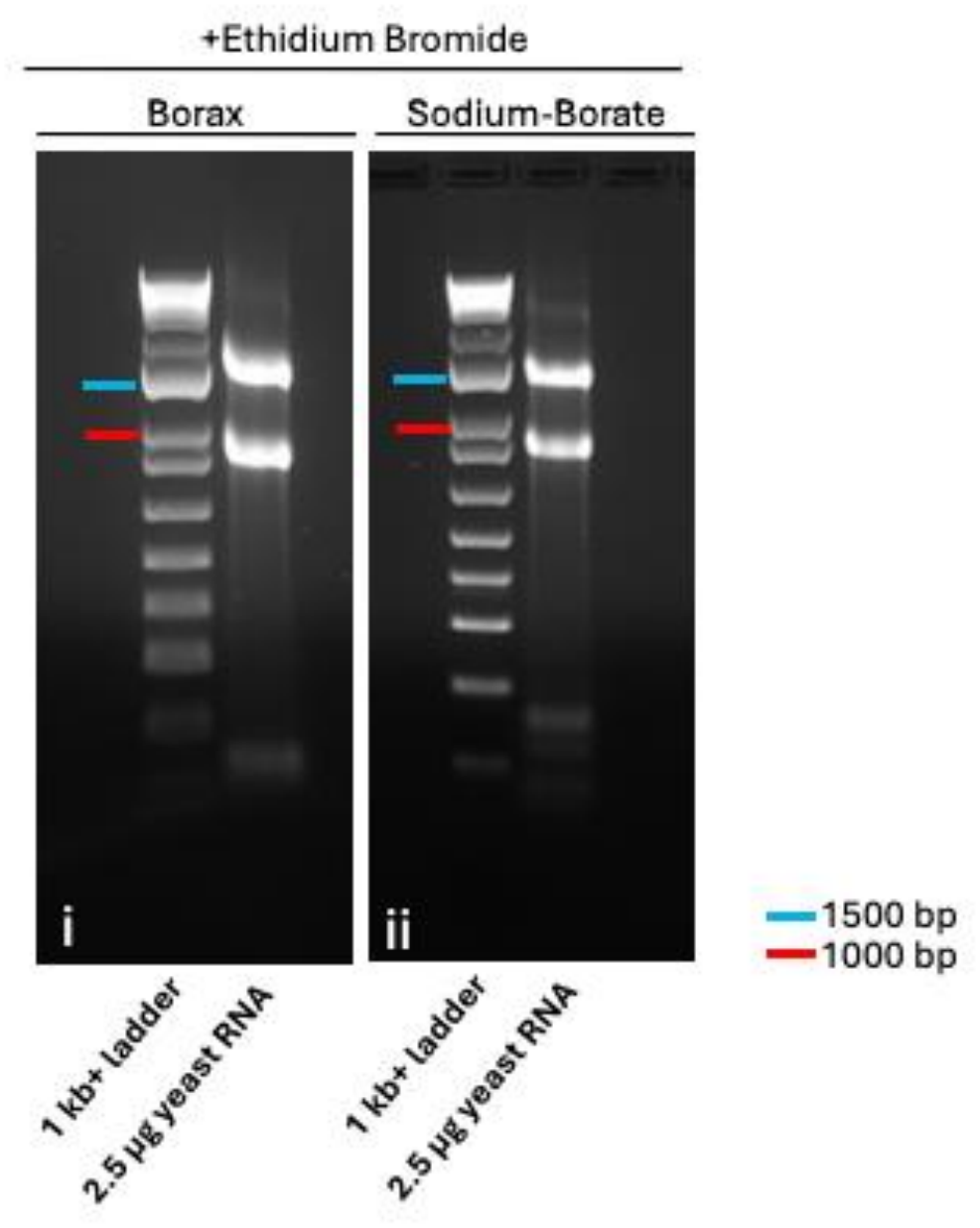
Household borax buffered gel electrophoresis efficiently resolves yeast RNA. Comparison between i) dilute household borax electrophoresis buffer versus ii) sodium-borate buffer, both with ethidium bromide. The 1.25% agarose gels were loaded identically with 8 µL of 1 Kb+ DNA ladder in lane one (on the left) and 2.5 µg of yeast total RNA. Gel electrophoresis was run at 80V until the dyes migrated out of the wells and then adjusted to 120V for the remainder of the run. The household borax buffer (i) performed nearly as well as the sodium-borate buffer (ii), based on maintenance of the gel integrity and efficient resolution of the yeast 18S and 25S rRNAs while using higher running voltages.

Based on the results shown here, we propose that sodium-borate and household borax running buffers demonstrate excellent performance for important ‘quick and easy’ RNA quality and integrity assessments. This is seen by the sodium-borate/borax buffers maintaining agarose gel integrity and excellent band resolution despite being subjected to higher running voltages. Contrarily, conventional TAE gels, when run at elevated running voltages (100V) similar to sodium-borate/borax gels, completely melt (Figure S1). Notably, the heat tolerance of the sodium-borate/borax gels allows the run time to be cut nearly by half. Equally important to running efficiency, for budget constrained labs or for teaching labs, the sodium-borate buffer and household borax alternative increases the cost effectiveness and thus accessibility of RNA gel electrophoresis by limiting the running buffer to boric acid and sodium hydroxide or household borax in water.

### Potential Caveats of the Method

The ‘quick and easy’ agarose gel RNA electrophoresis proposed here using sodium-borate/borax buffer serves solely to assess the integrity of RNA samples prior to their use in subsequent time-consuming and/or expensive assays. The main advantage of this sodium-borate buffer is the lack of denaturants and harsh chemicals – excluding the use of ethidium bromide for visualization – that add time, cost and intricacy to the assay while still providing RNA quality assessment. However, without these denaturants, RNA does not run true to size. Thus, it would be difficult to extract certain types of quantitative data from the method proposed here as secondary structures likely exist in the absence of denaturants. It has been suggested (Albaser, 2026) that household borax buffer could be denaturing; however, this claim was not experimentally validated. Instead, the proposed method of sodium-borate buffered gel electrophoresis is ideal for qualitative analysis of RNA sample integrity based on the prevalence of the small and large subunit rRNAs of the ribosome.

### Concluding Remarks

Sodium-borate running buffer enhances the time and cost efficiency of RNA gel electrophoresis for the purposes of a ‘quick and easy’ RNA quality assessment. Namely, with the use of sodium-borate or of dilute household borax electrophoresis buffer, band resolution of the 18S and 25/28S rRNA components of the ribosome (imperative to RNA quality assessment) are maintained despite higher running voltages and the absence of toxic denaturants. Based on this, the ‘quick and easy’ RNA quality assessment using household borax buffer lends itself to introductory biochemistry and molecular biology teaching labs due to its high cost and time efficiency. Importantly, we demonstrate that sodium-borate electrophoresis buffer can effectively resolve yeast and human RNA for quality assessment and propose that this method should also work with RNA from other organisms.

## Data Availability Statement

Data generated and analyzed throughout this study are provided in full within the published article.

## Author Contributions

Conceptualization: DMI, JMC, NM Formal analysis: DMI, JMC Funding acquisition: JMC Investigation: DMI

Methodology: DMI, AKV, ED, VLG Supervision: JMC

Validation: DMI Visualization: DMI

Writing – original draft: DMI

Writing – review & editing: DMI, JMC, MEB, NM, MM

## Acknowledgements

We thank all members of the Charette Lab for their helpful discussions and critical reading of the manuscript. We also thank Maureen Cesmystruk and Sylvia Henry for their administrative support. Lastly, we thank Lila Isfeld-Doherty and Dorothy Zbornak Boudreau-Charette for their editorial assistance.

## Declarations

Human breast cancer cell lines were purchased from the American Type Culture Collection (ATCC) and maintained following biosafety protocols in the Breast Cancer Cell and Molecular Research Lab led by Dr. Mousumi Majumder at Brandon University. They have acquired approval from the Brandon University Ethical Approval Committee (# 23056) and the Brandon University Biosafety Committee (# 2020-BIO-02).

