## Supplementary material for "The Fastest ‘Quick and Easy’ RNA Quality Assessment: Use of Sodium-Borate or of Household Borax as Running Buffer for RNA Gel Electrophoresis": Figure S1

**Figure S1.** Traditional TAE gel electrophoresis with ethidium bromide run at 120V (as per sodium-borate gels) demonstrates complete loss of gel structural integrity.

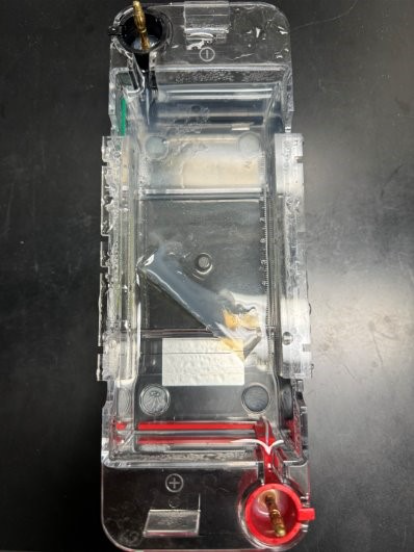
