## Supplementary material for "The Fastest ‘Quick and Easy’ RNA Quality Assessment: Use of Sodium-Borate or of Household Borax as Running Buffer for RNA Gel Electrophoresis": Figure S2

**Figure S2.** Sodium-borate buffered gel electrophoresis loaded with low-quality yeast and human total RNA samples demonstrate poor resolution of the 18S and 25/28S rRNAs, high abundance of low-molecular-weight RNA species and “smeary” banding patterns.

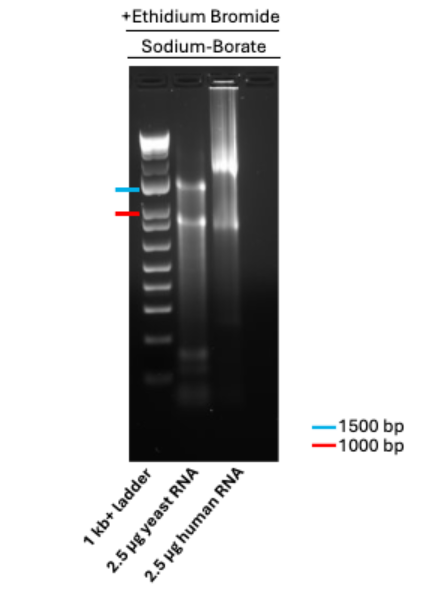
