## Supplementary material for "The Fastest ‘Quick and Easy’ RNA Quality Assessment: Use of Sodium-Borate or of Household Borax as Running Buffer for RNA Gel Electrophoresis": Table S1

**Table S1: Strains used within this study.**

| In-text Reference | Genotype | Strain/Cell Line | Concentration (ng/µL) | 260/230 | 260/280 | Available From |
| --- | --- | --- | --- | --- | --- | --- |
| **Yeast RNA** | *Saccharomyces cerevisiae* | GAL1::3xHA-Emg1  p414GPD-3xFLAG-D90G(Emg1) | 1365.4 | 2.3 | 2.4 | (Bernstein et al., 2004) |
| **Low-Quality Yeast RNA** | *Saccharomyces cerevisiae* | GAL1::3xHA-Emg1  p414GPD-3xFLAG-D90G(Emg1) | 753.68 | ND | ND | (Bernstein et al., 2004) |
| **Human RNA** | *Homo sapiens* | Hs 578-T (passage 28) | 1726.3 | 2.3 | 2.1 | American Type Culture Collection (ATCC) |
| **Low-Quality Human RNA** | *Homo sapiens* | SK-BR-3 (SKBR3; passage 23) | 2086.00 | ND | ND | American Type Culture Collection (ATCC) |
